# Lipid phase coexistence controls sticholysin I pore formation and membrane remodeling

**DOI:** 10.64898/2026.12.05.771623

**Authors:** Lohans Pedrera, Uris Ros, María Laura Fanani, Amy Won, María E. Lanio, Christopher M. Yip, Ana J. García-Sáez, Carlos Álvarez

## Abstract

Actinoporins are pore-forming toxins from sea anemones whose activity depends strongly on the lipid composition of the target membrane and is particularly favored by the presence of sphingomyelin (SM) and the coexistence of lipid phases. These proteins have been extensively studied to elucidate the general principles governing protein–membrane interactions and membrane remodeling. However, how liquid-ordered (Lo)/liquid-disordered (Ld) phase coexistence defines the mechanism of pore formation, and how the toxin in turn reshapes the membrane, remain poorly understood. Using giant unilamellar vesicles (GUVs), we show that Lo/Ld phase coexistence shifts permeabilization by the actinoporin sticholysin I (StI) toward an all-or-none mechanism. We further characterized StI binding to these phases and induced domain remodeling by combining GUVs with lipid monolayers and supported lipid bilayers, and using confocal, total internal reflection and atomic force microscopy imaging. StI binds preferentially to the Ld phase and accumulates at Lo/Ld boundaries. This accumulation remodels the Lo domains, consistent with a reduction in line tension, and has sterol-dependent consequences. In cholesterol-containing bilayers, StI increases the orientational order of both phases, whereas in the presence of ergosterol, it leads to the disappearance of the Lo domains without a detectable change in average order. Remodeling is more effective in the more ordered and condensed cholesterol-containing systems. We propose a bidirectional interplay between phase coexistence and StI activity, whereby lipid organization impacts pore formation, while the toxin remodels membrane domains in a sterol-dependent manner, with greater efficacy in membranes exhibiting higher initial order and condensation. These findings highlight the dynamic interplay between membrane composition, lateral organization, and protein activity as a determinant of membrane remodeling.

## INTRODUCTION

Sticholysin I (StI) is a potent pore-forming protein (PFP) produced by the Caribbean sea anemone *Stichodactyla helianthus* (1). StI belongs to the actinoporin protein family, which comprises basic PFPs found in sea anemones (2). Actinoporins consist of a single polypeptide chain of ∼20 kDa and display a high affinity for sphingomyelin (SM)-containing membranes in a fluid state (2). Actinoporins form pores in target cell membranes that disrupt cellular integrity and induce cell death. Due to this specific and efficient pore-forming capacity, actinoporins have attracted scientific interest as model systems to elucidate the fundamental molecular mechanisms involved in protein–membrane interaction, as well as for biomedical applications (3,4). Consequently, a detailed understanding of how biophysical membrane properties govern the pore-forming activity of actinoporins is of biological importance and critical for harnessing it for therapeutic applications.

The architecture of actinoporins is defined by a central β-sandwich fold, which comprises two parallel β-sheets arranged in a stacked configuration, flanked on either side by two α-helices (5–7). The α-helix oriented toward the N-terminus is directly involved in forming the membrane pore. Membrane recognition is mediated by a conserved binding site comprising an exposed cluster of aromatic residues and a binding site for phosphorylcholine (POC), the common polar headgroup of phosphatidylcholine (PC) and SM (6,7). Furthermore, the structural characterization of fragaceatoxin C, an actinoporin derived from *Actinia fragacea*, expanded this view by identifying a total of five lipid-binding sites per monomer (7). These include two primary sites for phospholipids containing POC in the polar headgroup, two additional sites for lipids with non-POC headgroups, and a critical site that connects two adjacent monomers within the oligomeric structure. These findings emphasize that lipids, especially SM, are not merely passive receptors but active participants that facilitate both the initial binding and the subsequent assembly of the pore.

The prevailing model of pore formation by actinoporins encompasses four key stages: initial binding to the membrane, protein oligomerization, insertion of the N-terminal helix and the final formation of a functional transmembrane pore (2,8). Over the years, several research groups have used model membrane systems with different lipid compositions to investigate this mechanism. These studies have consistently demonstrated that each step of this mechanism is modulated by the biophysical properties of the target membrane, including its fluidity (9–11), thickness (10,12), the presence of lateral phase segregation (13–16) and line tension (14,17). Understanding how these proteins actively reshape membrane topography and biophysical properties has been instrumental in elucidating the mechanisms underlying membrane remodeling and its broader implications for cellular function.

Here we investigated how membrane phase coexistence affects the binding and pore formation of StI, and how the toxin in turn remodels the membrane, using giant unilamellar vesicles (GUVs), lipid monolayers and supported lipid bilayers (SLBs) made of ternary DOPC:SM:sterol mixtures. We used sterols that induce Lo/Ld phase separation (cholesterol, Chol, and ergosterol, Erg) or that do not (cholestenone, Cln). The presence of sterols that induce phase coexistence increased the pore-forming capacity of StI and shifted permeabilization from a *graded* mechanism toward an *all-or-none* mechanism characterized by more stable pores. StI bound preferentially to the Ld phase, accumulated at Lo/Ld boundaries and remodeled the Lo domains, consistent with a reduction in line tension. This remodeling was more effective in the more ordered and condensed Chol-containing systems, where StI increased the orientational order of both phases, whereas in Erg-containing bilayers it led to the disappearance of the Lo domains without a detectable change in average order. Together, these results reveal a bidirectional interplay between lipid phase coexistence and the action of this actinoporin.

## RESULTS

### Lipid phase coexistence shifts StI-induced GUV permeabilization toward an *all-or-none* mechanism

To characterize the effect of lipid phase coexistence on the mode of action of StI, we studied its permeabilizing activity in GUVs made of 1,2-dioleoyl phosphatidylcholine (DOPC), SM and sterols (DOPC:SM:sterol, 1:1:1), where the sterols were Chol, Erg or Cln (Figure 1A). Initially, we characterized the lateral organization of lipids in the GUVs using fluorescence confocal microscopy with the lipophilic fluorescent probe DiD, which mainly partitions into the fluid Ld phase and is excluded from the Lo phase, so that Ld domains appear bright and Lo domains appear dark (Figure 1B). GUVs made of DOPC:SM:Chol and DOPC:SM:Erg exhibited an inhomogeneous distribution of DiD in their membranes, indicative of micrometer-scale coexistence of Lo and Ld phases (Figure 1B). In contrast, Cln did not promote phase separation in GUVs. DOPC:SM:Cln GUVs exhibited a homogeneous distribution of the fluorescent dye similar to that of the binary DOPC:SM (1:1) control, indicating that they are organized in the Ld phase (Figure 1B) (13). Permeabilization was assessed by monitoring the influx of the fluorescent probe Alexa 488 into GUVs. GUVs were considered permeabilized when their degree of filling reached ≥ 15%. The percentage of Chol-containing GUVs that were permeabilized 30 minutes after StI addition was ∼1.2-fold higher than that of the binary mixture (Figure 1C). In contrast, the corresponding values for mixtures containing Erg or Cln were not significantly different from the binary control (Figure 1C).

**Figure 1.**
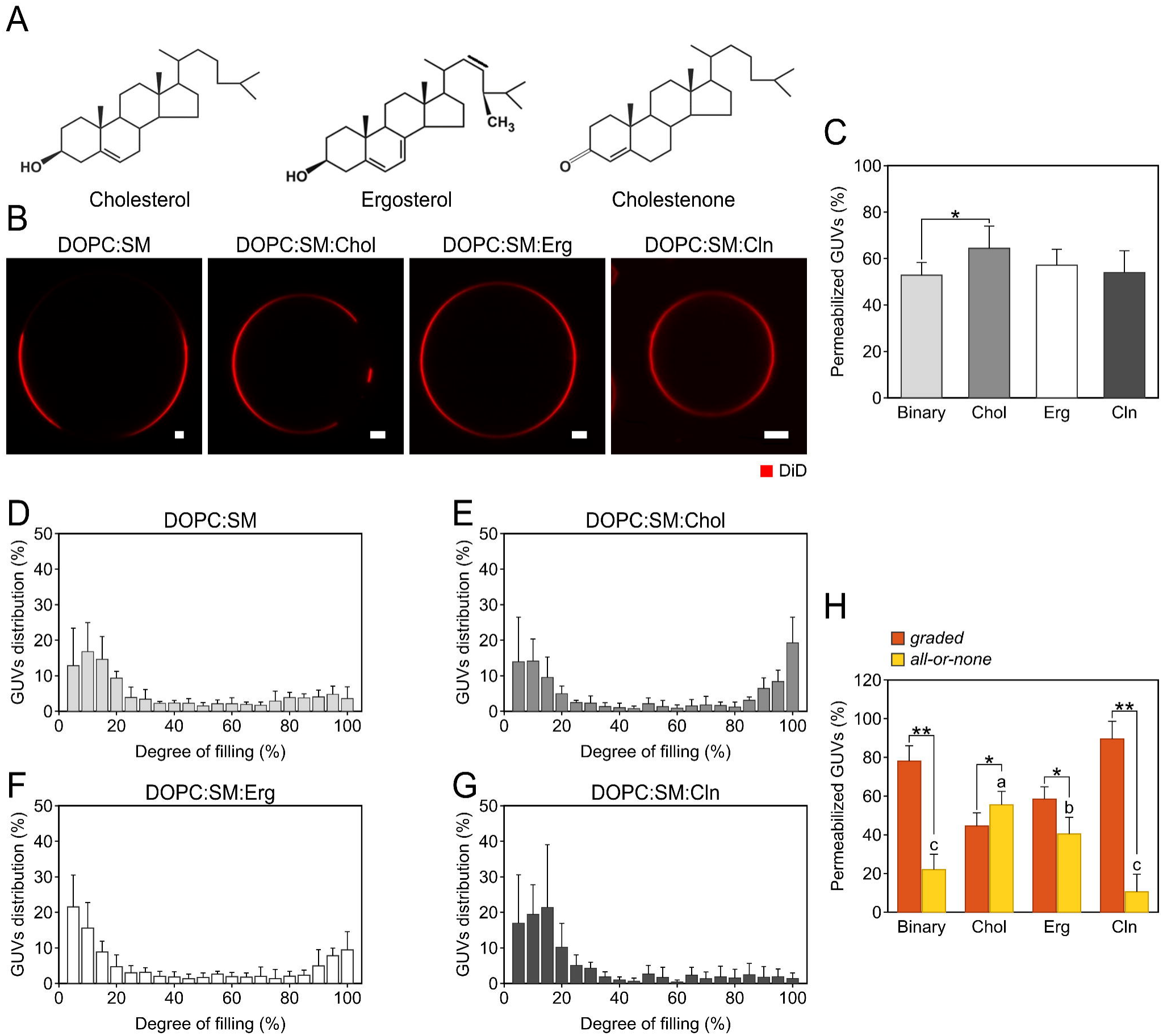
The presence of phase coexistence increases the proportion of vesicles permeabilized via an *all-or-none* mechanism. (A) Chemical structures of cholesterol (Chol), ergosterol (Erg) and cholestenone (Cln). (B) Representative confocal images (equatorial plane) of GUVs of the indicated compositions containing the fluorescent membrane dye DiD (0.1 mol%), which partitions into the Ld phase. Scale bars: 5 μm. (C) Percentage of permeabilized GUVs after 30 min incubation with StI (12 nM). (D–G) GUV distribution (%) as a function of the degree of filling with Alexa 488 after 30 min incubation with StI. Lipid compositions (molar ratio): (D) DOPC:SM (1:1), (E) DOPC:SM:Chol (1:1:1), (F) DOPC:SM:Erg (1:1:1) and (G) DOPC:SM:Cln (1:1:1). Bin size is 5%. Between 1000 and 1800 vesicles were analyzed per composition. (H) Mechanism of permeabilization by StI for each composition. Permeabilized GUVs (≥ 15% filling) were classified as *all-or-none* (yellow; > 85% filling) or *graded* (orange; 15–85% filling). Data are mean ± SD (n = 6 independent experiments). Statistical significance: (C) one-way ANOVA with Tukey’s post-hoc test versus DOPC:SM (*p < 0.05; the remaining comparisons were not significant); (H) Student’s t-test between mechanisms within each composition (*p < 0.05, **p < 0.01), and one-way ANOVA with Tukey’s test for the *all-or-none* columns across compositions (different letters above the *all-or-none* columns denote significant differences between compositions, p < 0.05).

To gain further insight into the influence of sterol composition on the StI pore formation mechanism, we determined the distribution of GUVs according to their degree of filling with the fluorescent probe Alexa 488, for each composition, 30 minutes after the addition of StI (Figure 1D–G). Two opposite mechanisms of membrane permeabilization have been described: the *all-or-none* and the *graded* mechanisms (11,18–20). The *all-or-none* mechanism is associated with the formation of stable pores, whereas the *graded* mechanism involves pores that are transient or whose size or number changes over time (11,18–20). In the *all-or-none* mechanism, once equilibrium is reached, the vesicles in the sample exhibit one of two states: they are either intact or totally permeabilized. In the *graded* mechanism, however, individual vesicles can exhibit a varying degree of filling at equilibrium. According to their degree of filling, the vesicles were classified into three categories: not permeabilized (< 15%), partially permeabilized (15–85%), or totally permeabilized (> 85%). GUVs containing Cln and those of the binary DOPC:SM mixture showed a greater heterogeneity in their degree of filling, which was mostly partial, suggesting that they were permeabilized via a *graded* mechanism (Figure 1D and G). Conversely, Chol- and Erg-containing vesicles showed an increased percentage of totally permeabilized vesicles, indicating a shift toward the *all-or-none* mechanism (Figure 1E and F).

We then calculated the percentage of permeabilized vesicles that followed the *graded* mechanism (15–85% degree of filling) and the *all-or-none* mechanism (> 85% degree of filling) (Figure 1H). As anticipated from the histogram analysis (Figure 1D and G), the percentage of DOPC:SM and DOPC:SM:Cln GUVs that were gradually permeabilized was ∼3.5-fold higher than the percentage permeabilized by the *all-or-none* mechanism, thereby confirming that the pore-forming activity of StI in vesicles of these compositions occurs via a *graded* mechanism (Figure 1H). Comparing the percentages of vesicles permeabilized by the *graded* and *all-or-none* mechanisms revealed that StI permeabilized DOPC:SM:Chol and DOPC:SM:Erg GUVs via a *mixed* mechanism, characterized by the coexistence of substantial proportions of vesicles permeabilized by both mechanisms (Figure 1H). In Chol-containing membranes, the *all-or-none* mechanism predominated in the population of permeabilized vesicles, whereas the *graded* mechanism prevailed in the Erg-containing system (Figure 1H).

Together, these results show that Chol- and Erg-containing membranes, which exhibit Lo/Ld phase coexistence, displayed an increased proportion of vesicles undergoing *all-or-none* permeabilization compared with the binary mixture, consistent with enhanced formation of stable pores. However, *all-or-none* and *graded* permeabilization coexisted in both membrane systems, with the latter remaining predominant in Erg-containing vesicles.

### StI binds the Ld phase and concentrates at Lo/Ld boundaries in phase-separated GUVs

To further characterize the mechanism of StI pore formation, we determined the lateral distribution of the toxin in GUVs of DOPC:SM:Chol and DOPC:SM:Erg, which exhibit Lo/Ld phase coexistence. For this purpose, we used the StI 125C mutant, labeled with the fluorescent probe Alexa 488 C5 maleimide (StI 125C-Alexa). This mutant reproduces the membrane-binding properties and pore-forming capacity of the wild-type protein (11). Figures 2A–D show fluorescence confocal microscopy images (equatorial planes in A and C, three-dimensional reconstructions in B and D) of GUVs made of DOPC:SM:Chol and DOPC:SM:Erg containing the fluorescent probe DiD (0.1 mol%), 30 minutes after their addition to a StI 125C-Alexa solution. Three-dimensional reconstructions of DOPC:SM:Chol and DOPC:SM:Erg GUVs revealed high fluorescence intensity at the edges of the Lo domains, attributable to StI 125C-Alexa accumulation (Figure 2B and D).

**Figure 2.**
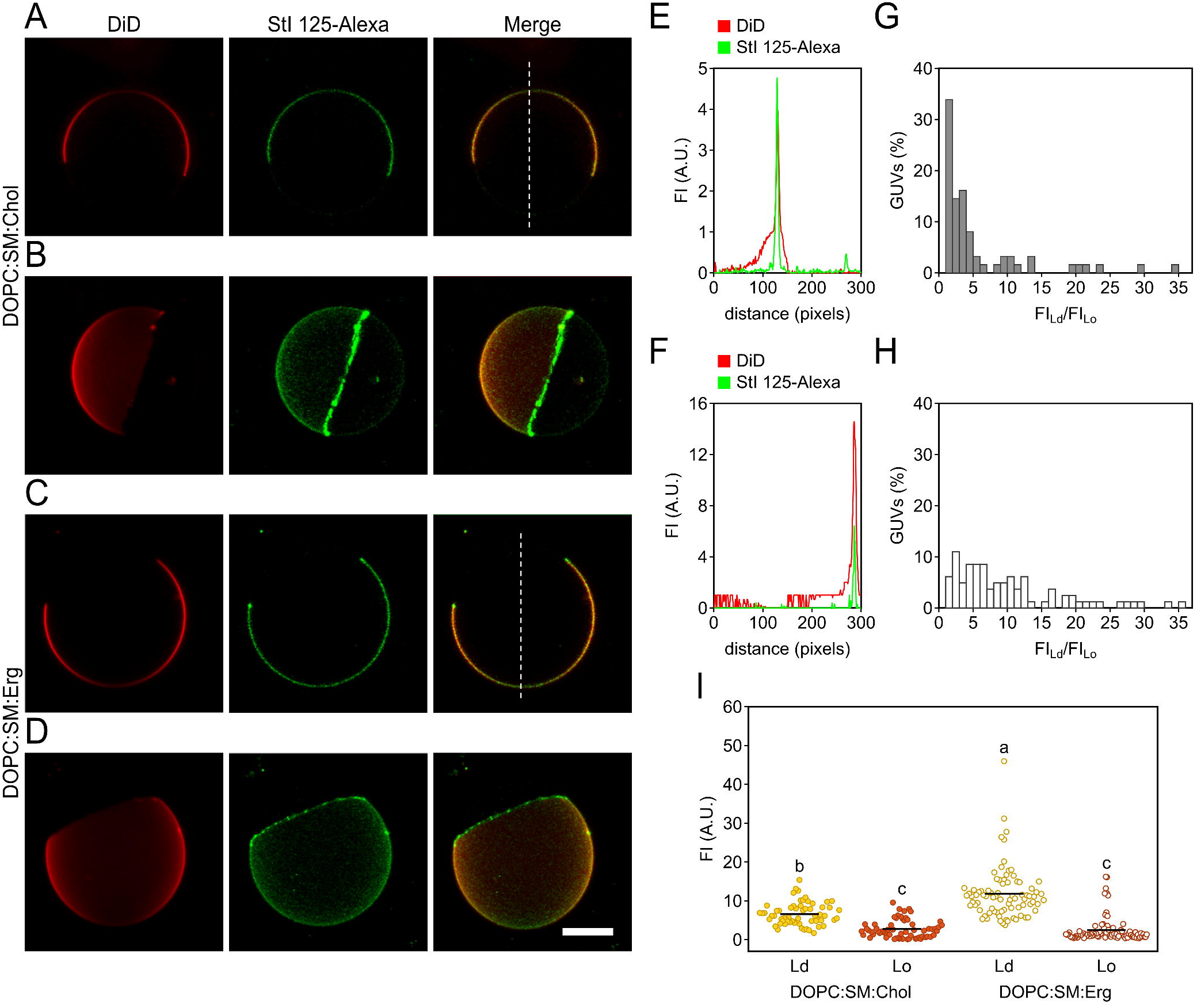
StI preferentially binds to the Ld phase and accumulates at Lo/Ld boundaries. Confocal microscopy images of GUVs after 30 min incubation with StI 125C-Alexa (green). GUVs contain the Ld-phase marker DiD (red, 0.1 mol%): (A, B) DOPC:SM:Chol (1:1:1) and (C, D) DOPC:SM:Erg (1:1:1). (A, C) Equatorial plane and (B, D) three-dimensional reconstructions of representative GUVs; the merged channels are shown on the right. Scale bar: 10 μm (applies to all images). (E, F) Fluorescence intensity (FI) profiles of DiD (red) and StI 125C-Alexa (green) along the dashed lines in (A) and (C), respectively. (G, H) Distribution of the partition ratio of StI 125C-Alexa, calculated as the FI in the Ld phase divided by the FI in the Lo phase (FI_Ld_/FI_Lo_), in (G) DOPC:SM:Chol and (H) DOPC:SM:Erg GUVs. (I) FI of StI 125C-Alexa in the Ld and Lo phases. Each dot represents one vesicle (n = 62 for DOPC:SM:Chol and n = 82 for DOPC:SM:Erg, from three independent experiments); horizontal lines indicate the mean. Statistical significance was assessed by one-way ANOVA with Tukey’s post-hoc test; different letters denote significant differences (p < 0.05). Experimental conditions: StI 125C-Alexa 488 concentration: 10 nM; buffer: PBS, pH 7.4; temperature: 23 ± 2 °C.

StI 125C-Alexa exhibited preferential binding to the Ld phase, as evidenced by its colocalization with the lipophilic probe in DOPC:SM:Chol and DOPC:SM:Erg vesicles. The fluorescence intensity profiles across the vesicles show overlapping DiD and StI 125C-Alexa peaks (Figure 2E and F). Quantitative analysis of StI 125C-Alexa fluorescence intensity (FI) in the Ld and Lo phases of both compositions confirmed that the toxin binds preferentially to the Ld phase (Figure 2G and H). This preference was highly heterogeneous among vesicles, with fluorescence partition ratios (FI_Ld_/FI_Lo_) ranging from ∼1 to ∼35. A comparison of StI 125C-Alexa fluorescence intensity in GUVs made of DOPC:SM:Chol and DOPC:SM:Erg revealed that the Ld phase of Erg-containing vesicles binds approximately twice as much protein as that of the Chol-containing vesicles, whereas toxin binding was similar in the Lo phase of both compositions (Figure 2I). Together, these results indicate that StI binds preferentially to the Ld phase, with higher binding in Erg- than in Chol-containing membranes, and accumulates at Lo/Ld boundaries, which may influence the properties of the bilayer.

### StI remodels membrane topography and promotes lipid mixing, consistent with reduced line tension

To investigate whether StI binding affects membrane topography, we visualized the lateral organization of DOPC:SM:Chol and DOPC:SM:Erg lipid monolayers and SLBs, which exhibit Lo/Ld phase coexistence, using fluorescence microscopy and atomic force microscopy (AFM).

In mixtures with Lo/Ld phase coexistence, the round shape of Lo domains reflects the dominance of line tension over intradomain dipolar repulsion (21–25).

Epifluorescence microscopy images of DOPC:SM:Chol and DOPC:SM:Erg monolayers containing the fluorescent dye Rh-PE (1 mol%) revealed the coexistence of a bright Ld phase enriched in DOPC and a dark Lo phase enriched in SM and the corresponding sterol (Figure 3A and B). The addition of StI altered the monolayer topography, inducing the elongation of the Lo domains and rendering their borders irregular and jagged. These changes in domain shape are consistent with a decrease in line tension at the phase boundaries. Remodeling was faster in Chol- than in Erg-containing monolayers, as evidenced by the remodeling time, defined as the time required for the Lo domains to lose their circular shape (Figure 3C). Furthermore, the extent of remodeling in DOPC:SM:Erg monolayers was less pronounced, as evidenced by the persistence of Lo domains with relatively smooth edges even at extended time points (Figure 3B, t = 120 s).

**Figure 3.**
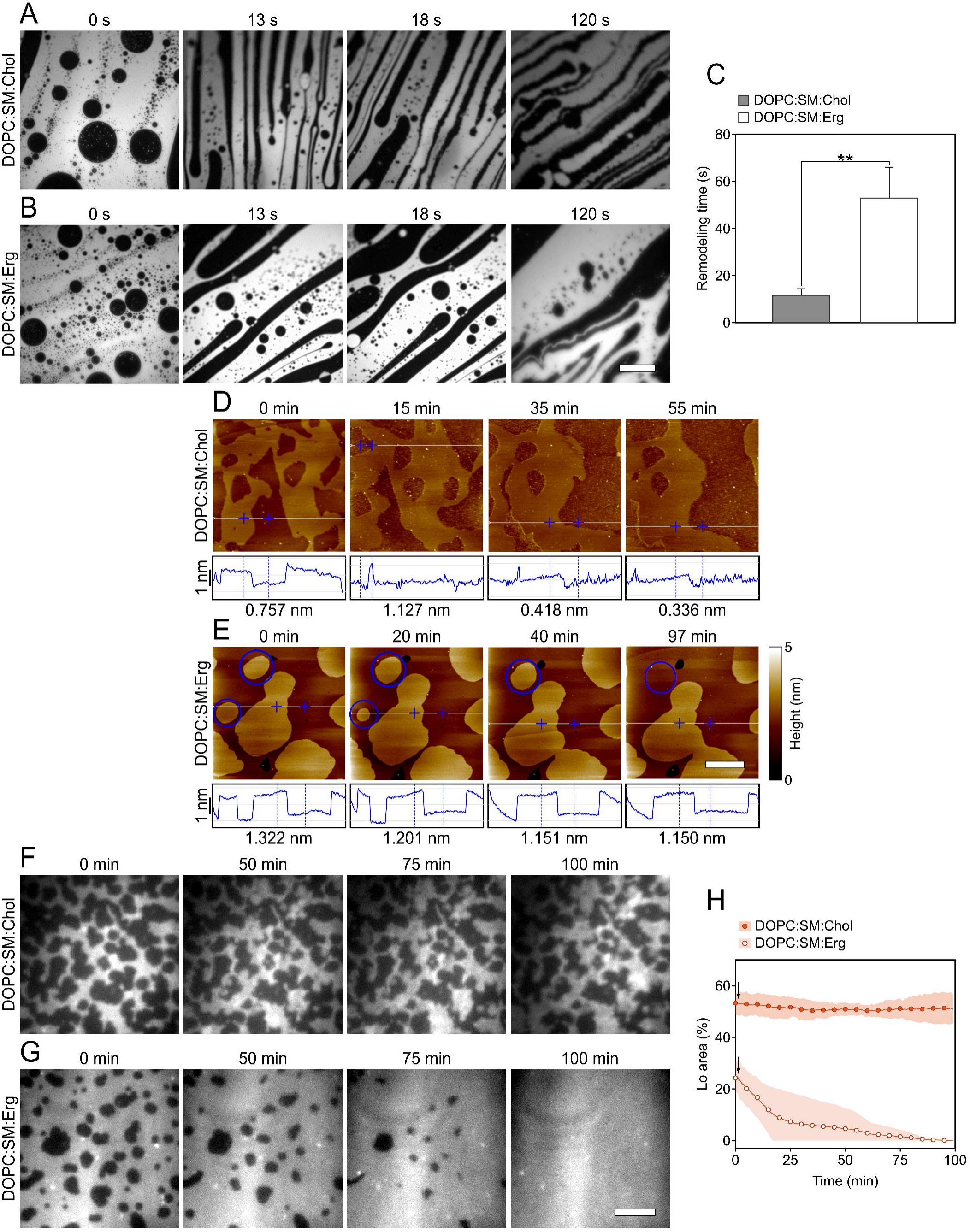
StI remodels lipid monolayers and bilayers with Lo/Ld phase coexistence. (A, B) Time-lapse epifluorescence microscopy images of lipid monolayers at the air-water interface before and after addition of StI (0.8 μM). Lipid composition: (A) DOPC:SM:Chol (1:1:1) and (B) DOPC:SM:Erg (1:1:1), both containing Rh-PE (1 mol%). Scale bar: 40 μm (applies to A and B). (C) Time required for StI to remodel the Lo domains in the monolayers, defined as the time needed for the domains to lose their circular shape. Data are mean ± SD (n = 3 independent experiments). Significance was determined by a Student’s t-test (**p < 0.01). Monolayer buffer: TBS (10 mM Tris–HCl, 145 mM NaCl, pH 7.4); initial surface pressure (π_0_): 20 mN/m. (D, E) Time-lapse AFM topographic images of SLBs before and after addition of StI (0.5 μM) for compositions (D) DOPC:SM:Chol (1:1:1) and (E) DOPC:SM:Erg (1:1:1). White lines indicate the cross-section whose height profile is shown below each image. Blue crosses mark the points used to calculate the height difference between phases (vertical dashed lines in the profiles); the resulting value is indicated below each profile (at 15 min in D, the crosses mark a protein aggregate on the Ld phase). In E, circles mark Lo domains that dissipated during the experiment. Scale bar: 5 μm (the bar in E applies to D and E). The color bar indicates height (nm). (F, G) Representative time-lapse TIRFM images of SLBs before and after addition of StI (0.5 μM) for compositions (F) DOPC:SM:Chol (1:1:1) and (G) DOPC:SM:Erg (1:1:1), containing the fluorescent probe DiI (1 mol%). DiI partitions preferentially into the Ld phase, rendering the Lo domains dark. Scale bar: 5 μm (applies to F and G). (H) Relative area of the Lo phase in SLBs following StI addition (0.5 μM), calculated from the TIRFM images. Data are mean ± SD (n = 3 independent experiments); arrows indicate the time of StI addition. Bilayer buffer: HEPES, pH 7.4. All experiments were conducted at 23 ± 2 °C.

In SLBs, both compositions exhibited phase coexistence (Figure 3D and E), with the lighter Lo phase ∼0.8 nm (Chol) or ∼1.3 nm (Erg) taller than the darker Ld phase (26–28). After the addition of StI to DOPC:SM:Chol SLBs, the Ld phase showed a progressive increase in height, suggesting a preferential binding of the protein to this phase (Figure 3D). Concurrently, bright protein aggregates, protruding above the Ld phase, appeared at the edges of Lo domains and became more prominent over time, consistent with the accumulation of StI at Lo/Ld boundaries observed in GUVs (Figure 2A and B). The accumulation of StI in the Ld phase reduced the height mismatch between lipid phases by ∼50% after 35–55 minutes compared to the initial state (Figure 3D). Furthermore, StI progressively altered the membrane topography, although the area occupied by the Lo phase barely changed. In DOPC:SM:Erg SLBs, the height difference between the Lo and Ld phases progressively decreased after StI addition, becoming ∼13% smaller after 97 minutes compared with the initial state (t = 0 min) (Figure 3E). StI also remodeled the bilayer topography, as evidenced by the gradual reduction in size of the small Lo domains, culminating in their eventual disappearance, which is consistent with lipid mixing between the two phases.

Total internal reflection fluorescence microscopy (TIRFM) visualization of DOPC:SM:Chol and DOPC:SM:Erg SLBs labeled with DiI (1 mol%) confirmed these findings. DiI preferentially partitions into the Ld phase (29), rendering the Lo domains dark. In DOPC:SM:Erg SLBs, the Lo phase progressively shrank and disappeared in all experiments, at times ranging from ∼20 to ∼90 minutes after StI addition, producing a time-dependent decrease in its relative area, whereas in DOPC:SM:Chol SLBs the Lo area remained nearly constant (Figure 3F, G and H).

Collectively, our results are consistent with a time-dependent decrease in line tension at phase boundaries upon StI binding, driven by the accumulation of the toxin within the Ld phase and at the edges of Lo domains, which destabilizes phase separation and promotes lipid mixing, an effect that is more pronounced in Erg-containing membranes.

### StI increases the orientational order of Chol-containing membranes and eliminates Lo domains in Erg-containing membranes

In addition to imaging SLB topography, TIRFM can be used to determine the orientational order parameter (P_2_) of fluorescent probes incorporated into the membrane using polarized excitation (30–33) (Figure 4A–D). A P_2_ value of −0.5 indicates that the absorption dipole of the probe is oriented parallel to the membrane plane, whereas a value of 1 indicates a perpendicular orientation. DOPC:SM:Chol and DOPC:SM:Erg SLBs containing DiI (1 mol%) showed higher fluorescence intensity under p-polarized than under s-polarized excitation, indicating that the DiI absorption dipole is not oriented strictly parallel to the membrane plane. Accordingly, the average P_2_ values were close to zero in the Chol- and Erg-containing bilayers, corresponding to a broad orientational distribution of the probe with only a slight preference for the membrane plane (negative P_2_) or the membrane normal (positive P_2_).

**Figure 4.**
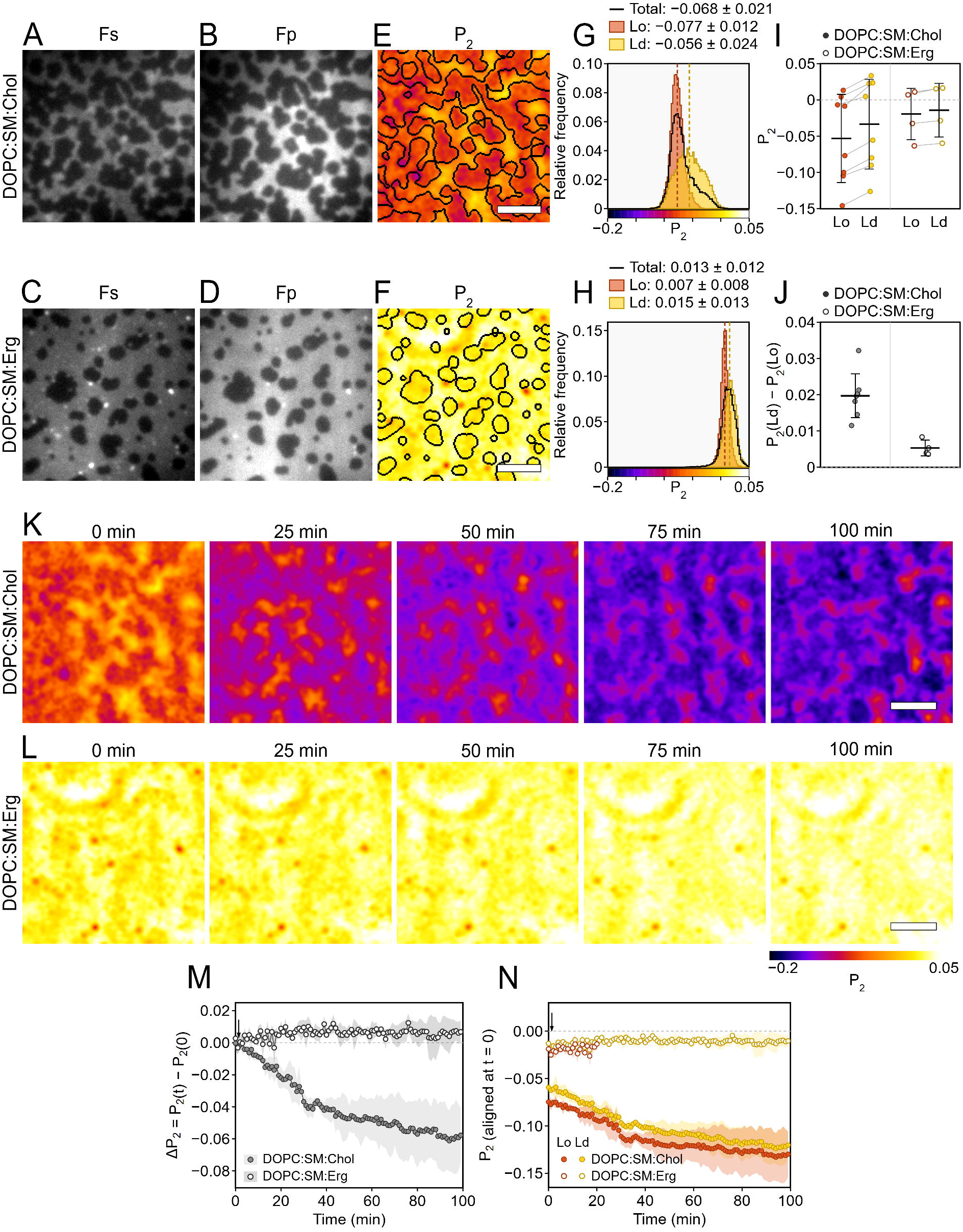
StI increases the orientational order of Chol-containing bilayers and eliminates Lo domains in Erg-containing bilayers. (A–F) Representative pTIRFM images of SLBs before StI addition. Lipid composition: DOPC:SM:Chol (1:1:1; A, B, E) and DOPC:SM:Erg (1:1:1; C, D, F), both containing DiI (1 mol%). Images were obtained with s-polarized (Fs; A, C) or p-polarized (Fp; B, D) evanescent excitation. (E, F) P_2_ maps calculated from the Fs and Fp images; black contours delimit the Lo/Ld phase boundaries, defined from the Fs + Fp images. (G, H) Histograms of P_2_ for the entire image (black line) and for the Lo (red) and Ld (yellow) phases; dashed lines mark the mean of each phase. Values are mean ± SD of the pixels. The color scale for P_2_ is shown below L. (I) P_2_ of the Lo and Ld phases in individual bilayer regions before StI addition (one point per region; n = 8 for DOPC:SM:Chol, filled circles, and n = 4 for DOPC:SM:Erg, open circles). Gray lines join the Lo and Ld values of the same region; black bars indicate mean ± SD. (J) Difference between the P_2_ of the Ld and Lo phases, P_2_(Ld) − P_2_(Lo), in the same regions. (K, L) Representative time-lapse P_2_ maps of DOPC:SM:Chol (K) and DOPC:SM:Erg (L) bilayers before and after StI addition (0.5 μM). (M) Time course of the change in global bilayer P_2_ after StI addition (ΔP_2_ = P_2_(t) − P_2_(0), where P_2_(0) is the mean of the first three frames, 0–2 min). (N) Time course of the absolute P_2_ of the Lo (red) and Ld (yellow) phases, aligned at t = 0–2 min; Lo is shown only while it is present in all replicates. In M and N, filled circles correspond to DOPC:SM:Chol and open circles to DOPC:SM:Erg; symbols are the mean and shaded areas the SD of three independent experiments, and arrows indicate the time of StI addition. Scale bar: 5 μm (applies to A–C, E–G, K and L). Experimental conditions: buffer: HEPES, pH 7.4; T: 23 ± 2 °C.

Using masks generated from the polarization-independent intensity (Fs + Fp), we calculated P_2_ separately for the Lo and Ld phases from the P_2_ maps (Figure 4E–H). In both compositions, P_2_ was lower in the Lo than in the Ld phase, indicating that DiI is oriented more parallel to the bilayer plane in the more ordered Lo phase. P_2_ values were, on average, higher in Erg- than in Chol-containing bilayers (Figure 4I), while the difference between P_2_ in the Ld and Lo phases was ∼4-fold larger in DOPC:SM:Chol than in DOPC:SM:Erg (Figure 4J). This indicates that Erg-containing bilayers are characterized by a more disordered environment where the two phases are similar in order.

After StI addition, the mean P_2_ of DOPC:SM:Chol bilayers progressively shifted to more negative values (Figure 4K and M), which indicates a progressive reorientation of DiI toward the membrane plane and, therefore, an increase in lipid orientational order. Most of the change occurred during the first 40 minutes and affected the Lo and Ld phases to a similar extent (Figure 4N). In contrast, the global P_2_ of DOPC:SM:Erg bilayers remained essentially unchanged, as did that of the Ld phase (Figure 4L–N), even though the Lo domains disappeared in these bilayers between ∼20 and ∼90 minutes after StI addition (Figure 3G and H). Thus, StI increases the overall orientational order of Chol-containing bilayers, affecting both phases. In contrast, Erg-containing bilayers, which exhibit lower initial order and a smaller difference in order between the Lo and Ld phases, show no detectable change in average orientational order despite phase mixing. This indicates that domain mixing does not necessarily translate into changes in the overall orientational order of the bilayer.

## DISCUSSION

The molecular mechanism by which actinoporins form pores has been extensively investigated due to their biomedical interest (34–37) and their role as models to study protein–lipid interactions (38). Here, we characterized how membrane phase coexistence, dictated by sterols, affects the mode of action of StI, and how this protein in turn modifies the organization of the lipid bilayer. We performed single-vesicle permeabilization assays in GUVs and compared binding to the Lo and Ld phases in vesicles, monolayers and SLBs of DOPC:SM:sterol (1:1:1) containing either Chol or Erg, which promote Lo phase formation, or Cln, which does not (23,39).

The presence of either Chol or Erg favors an all-or-none mechanism of GUV permeabilization, which could only partially explain the higher permeabilizing activity of StI in Chol-containing vesicles. Pore formation likely occurs mainly in the Ld phase, considering that protein insertion into the Lo phase is unfavorable because it requires disrupting its tight lipid packing (40). Therefore, a smaller Ld area in Chol-containing GUVs (23) would concentrate StI more, despite the greater binding to the Ld phase of Erg-containing GUVs. Cln, which reduces membrane order and flip-flops faster than Chol and Erg (41,42), behaved like the binary mixture; in both cases, the lower lipid order may destabilize pores and favor a graded mechanism. Accordingly, we previously showed that high membrane fluidity favors protein diffusion and oligomerization but affects pore stability and size (11).

As reported for EqtII (16,40), StI binds preferentially to the Ld phase and accumulates at Lo/Ld interfaces in GUVs and SLBs. Packing defects at these interfaces could lower the energetic barrier for insertion of the amino-terminal segment. Such defects include greater exposure of SM, which could favor membrane recognition by actinoporins, and of lipid hydrocarbon segments arising from hydrophobic mismatch. It was shown that binding of EqtII to the interface is transient (40), which suggests that the toxin first binds there and then diffuses into the Ld phase. Assuming that partitioning follows the toxin’s concentration gradient, the smaller Lo phase would saturate first, leaving the Ld phase with the higher proportion of toxin.

StI deforms the edges of the Lo domains in monolayers, consistent with a decrease in line tension. This remodeling is faster in Chol than in Erg monolayers, which can be attributed to the greater fluidity of the Ld phase of Chol monolayers relative to their Lo phase and to both phases of the Erg mixture (13), and hence to its greater deformability. In SLBs, StI also reduces the height difference between the Lo and Ld phases, more markedly in Chol than in Erg, and the Lo phase disappears in Erg bilayers but undergoes only a minor change in Chol bilayers. The reduction in line tension suggested by these changes may arise from a decline in hydrophobic mismatch at the Lo/Ld interfaces as the protein accumulates in the thinner Ld phase, which could lower the free energy of the interfacial region and promote lipid mixing. These results agree with previous AFM findings on the effect of StI and StII on line tension (17).

In Chol-containing SLBs, remodeling is accompanied by an increase in the orientational order of both phases to a similar extent, whereas the average order of Erg-containing bilayers does not change detectably. Membrane binding, oligomerization and insertion of the amino terminus of StI could immobilize lipids by bringing them into protein cavities, which would reduce intermolecular distances, increase van der Waals interactions and enhance packing. It was proposed that EqtII causes an expansion of the Lo phase area, depleting the Ld phase, and induces raft-like domains with Lo-like ordering in cells (43). This behavior is not exclusive to actinoporins: cytotoxic oligomers of the prion protein fragment PrP(106–126) likewise abolish domain separation and reduce membrane disorder in zwitterionic bilayers containing cholesterol-rich ordered domains, as revealed by a comparable combination of AFM and polarized TIRF microscopy (44). Despite binding more strongly to the Ld phase of Erg-containing GUVs, StI does not detectably change its order, possibly because Erg-containing bilayers start from a more disordered environment with little difference between phases. Therefore, phase mixing, evidenced by the disappearance of the Lo domains, does not seem to be reflected in the orientational order of the bilayer. Taken together, the efficacy of StI-induced remodeling is greater the more condensed and ordered the initial state of the membrane, as in the Chol-containing mixtures. Remodeling is faster in Chol monolayers, the height mismatch between phases decreases to a greater extent (∼50% versus ∼13%), and the orientational order increases only in the Chol-containing bilayers. In Erg-containing bilayers, whose Lo domains are smaller and less ordered, remodeling instead takes the form of the disappearance of these domains.

StI may be regarded as a third component that partitions into the Ld phase and is line-active at the Lo/Ld boundary (45). In Erg-containing bilayers, which bind more toxin, it would stabilize the Ld phase thermodynamically, so that it expands until the Lo domains vanish, without a detectable change in order. In Chol-containing bilayers, which bind less toxin, it instead thickens and orders the Ld phase, reducing hydrophobic mismatch and line tension. This second route appears more efficient for assembling the stable pores of the all-or-none mechanism.

In summary, in bilayers with phase coexistence, StI binds preferentially to the Ld phase and accumulates at Lo/Ld boundaries, and a large proportion of the vesicles are permeabilized via a stable all-or-none mechanism. StI binding is also consistent with a decrease in line tension, promotes phase mixing in Erg-containing bilayers and increases the orientational order of Chol-containing membranes, which may reduce subsequent protein binding and oligomerization. This limitation could be compensated by greater pore stability. In living cells, pores of varying stability and size are likely distributed heterogeneously across the plasma membrane, reflecting its diverse fluidity and lipid order (8). These findings indicate that the final impact of each membrane permeabilization mode on the cell probably depends on its physical state and composition.

## MATERIALS AND METHODS

### Chemicals and Reagents

StI was purified from the sea anemone *Stichodactyla helianthus* as previously described (1). The StI 125C mutant was labeled with Alexa 488 C5 maleimide (11). The lipids 1,2-dioleoyl-sn-glycero-3-phosphocholine (DOPC), egg sphingomyelin (SM), cholesterol (Chol), ergosterol (Erg), cholestenone (Cln) and 1,2-dioleoyl-sn-glycero-3-phosphoethanolamine-N-(lissamine rhodamine B sulfonyl) (Rh-PE) were purchased from Avanti Polar Lipids (Alabaster, AL, USA). The fluorescent probes 1,1′-dioctadecyl-3,3,3′,3′-tetramethylindodicarbocyanine perchlorate (DiD), 1,1′-dioctadecyl-3,3,3′,3′-tetramethylindocarbocyanine perchlorate (DiI) and Alexa 488 C5 maleimide were obtained from Invitrogen (Eugene, OR, USA). Solvents and chemicals were of the highest commercial purity available.

### Preparation of GUVs

GUVs of DOPC:SM:sterol (1:1:1) or DOPC:SM (1:1) were prepared by the electroformation procedure (46). A total of 3 μL of the corresponding lipid mixture (2 mg/mL) containing 0.1 mol% DiD in chloroform:methanol (2:1, v/v) were deposited on the platinum wires of the electroformation chamber. After solvent evaporation, the wires were immersed in 350 μL of sucrose (300 mM) and electroformation proceeded for 2 h (10 Hz, 1.2 V) at 65 °C followed by 45 min at 2 Hz, 1.2 V.

### Binding of StI to GUVs

A volume of 50 μL of GUVs containing DiD (0.1 mol%) were added to a LabTec chamber (Nalge Nunc International, Rochester, NY, USA) containing 200 μL of StI 125C-Alexa in PBS (10 nM). LabTec chambers were previously incubated with bovine serum albumin (BSA) (10 mg/mL) for 30 min to prevent nonspecific binding of the protein to the chambers. GUVs were observed 30 min after StI addition on an LSM710 confocal fluorescence microscope using a C-Apochromat 40×/1.2 NA water immersion objective (Zeiss, Jena, Germany) at 23 ± 2 °C. The excitation light was from an Ar-ion laser (488 nm) and a He-Ne laser (633 nm). The binding of the protein to the vesicles was estimated at the surface of the vesicles with the plugin Radial Profile Angle (Fiji, NIH, USA). The partition of StI 125C-Alexa between the Ld and Lo phases was expressed as the ratio of its fluorescence intensity in the Ld and Lo regions (FI Ld/FI Lo).

### Permeabilization of GUVs

The pore-forming activity of StI (12 nM) was measured by adding free Alexa 488 (100 nM) in PBS to the vesicles and gently mixing. The experiments were performed in LabTec chambers (Nalge Nunc International, Rochester, NY, USA), previously blocked with BSA, on an LSM710 microscope with a C-Apochromat 40×/1.2 NA water immersion objective using argon (488 nm) and He-Ne (543 nm and 633 nm) lasers for excitation. Images were processed automatically using home-made software implemented in MATLAB (The MathWorks, Inc., Natick, MA, USA) (47). The percentage of GUV filling at 30 min was calculated as follows:

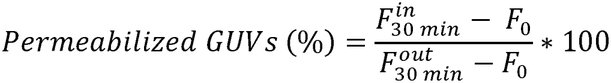

Where 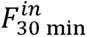 and 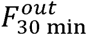 are the average fluorescence intensities inside and outside GUVs at 30 min, respectively, and *F*_0_ is the background fluorescence. GUVs were considered non-permeabilized when their filling was < 15% and permeabilized when it was ≥ 15%. Permeabilized GUVs were further classified as partially permeabilized (graded mechanism; 15– 85% filling) or totally permeabilized (all-or-none mechanism; > 85% filling) (11).

### Lipid monolayers

Lipid monolayers of DOPC:SM:Chol or DOPC:SM:Erg (1:1:1) containing Rh-PE (1 mol%) were formed at the air-water interface by spreading the lipid mixture in chloroform on a subphase of TBS (10 mM Tris–HCl, 145 mM NaCl, pH 7.4) until an initial surface pressure (π0) of 20 mN/m was reached. The lateral organization of the monolayers was observed by epifluorescence microscopy at 23 ± 2 °C. StI was injected into the subphase to a final concentration of 0.8 μM. The remodeling time was defined as the time required for the Lo domains to lose their circular shape.

### Supported lipid bilayers

SLBs of DOPC:SM:Chol or DOPC:SM:Erg (1:1:1) were formed on freshly cleaved mica in HEPES buffer, pH 7.4. For fluorescence experiments, the lipid mixtures contained DiI (1 mol%). All experiments were performed at 23 ± 2 °C. StI was added to a final concentration of 0.5 μM.

### Atomic force microscopy

Topographic images were acquired in tapping mode, as a function of time, at a scan rate of 1 Hz, using SNL-10 probes (Veeco Probes, USA) with oscillation frequencies of 7–10 kHz. Imaging was performed on a Digital Instruments MultiMode atomic force microscope (Veeco, USA) equipped with a Nanoscope IIIA Bioscope digital controller (Bruker Nano Surfaces, USA) in buffer, before and at different times after StI addition. The height difference between the Lo and Ld phases was measured from cross-section profiles of the topographic images, between points located on each phase.

### Polarized total internal reflection fluorescence microscopy (pTIRFM)

SLBs containing DiI (1 mol%) were imaged by pTIRFM on mica. DiI was excited with a 532 nm laser. Images were acquired with a cooled (−80 °C) Photometrics CCD camera (512 × 512 pixels, 16 bits, 10 MHz readout, exposure times of 10–50 ms) controlled with Micro-Manager 1.4.11, alternating s-polarized (Fs) and p-polarized (Fp) evanescent excitation at an angle of incidence of 60°. One Fs/Fp pair was recorded every 60 s for up to 100 min after StI addition (0.5 μM) at 23 ± 2 °C. The camera offset (5000 counts) was subtracted from all images.

### Calculation of the orientational order parameter

The orientational order parameter P_2_ of DiI was calculated pixel by pixel from the Fp/Fs ratio (R), as previously reported (30–33): P_2_ = (Ix + Iz − Iy R)/(Ix − 2Iz − Iy R), where Ix, Iy and Iz are the components of the evanescent field intensity, calculated from the angle of incidence (60°) and the refractive indices of water (1.3326) and mica (1.5750). A P_2_ value of −0.5 indicates that the absorption dipole of the probe is parallel to the membrane plane, and a value of 1 indicates a perpendicular orientation. To correct for differences in the illumination profiles of the s- and p-polarized beams, the Fp images were normalized by the ratio of the Gaussian-filtered Fp and Fs images and by the global Fp/Fs ratio of the illuminated region, and the ratio images were smoothed. The Lo and Ld phases were segmented from the polarization-independent intensity (Fs + Fp), normalized by its Gaussian-filtered image, using an Otsu threshold. Regions smaller than 15 pixels were assigned to the surrounding phase, and the mean P_2_ of each phase was calculated from the corresponding pixels.

### Statistical analysis

Data are presented as mean ± SD. Differences among more than two groups were evaluated by one-way ANOVA followed by Tukey’s post-hoc test, and differences between two groups by Student’s t-test; p < 0.05 was considered significant.

### AI use declaration

GPT-5.5 (OpenAI), GitHub Copilot and Claude (Sonnet 5 or Opus agents) were used to improve the clarity, grammar, and organization of the manuscript. GitHub Copilot and Claude (Sonnet 5 or Opus agents) were also used to assist in creating Python scripts to process experimental data.

The AI was not used to generate data or draw scientific conclusions. All content was reviewed and approved by the authors, who take full responsibility for the manuscript.

## AUTHOR CONTRIBUTIONS

Lohans Pedrera: Conceptualization, Methodology, Investigation, Formal analysis, Funding acquisition, Writing – original draft, Writing – review & editing. Uris Ros: Conceptualization, Methodology, Writing – review & editing. María Laura Fanani: Methodology, Supervision, Writing – review & editing. Amy M. Won: Methodology. María E. Lanio: Supervision, Validation, Writing – review & editing. Christopher M. Yip: Conceptualization, Supervision, Writing – review & editing. Ana J. García-Sáez: Methodology, Supervision, Writing – review & editing. Carlos Álvarez: Conceptualization, Formal analysis, Funding acquisition, Project administration, Supervision, Writing – original draft, Writing – review & editing.

## ACKNOWLEDGMENTS

This study was supported by the International Foundation for Science, Sweden (grants 5194-1 and 5194-2 to L.P. and 4616-1 and 4616-2 to U.R.); the Consejo Nacional de Investigaciones Científicas y Técnicas (CONICET, PIP 2025); the Agencia Nacional de Promoción Científica y Tecnológica (ANPCyT, FONCyT PICT 2021-00766); the Secretary of Science and Technology of the Universidad Nacional de Córdoba (SECyT-UNC, Proyecto Consolidar 2023), Argentina; and the Cuban National Program on Basic and Natural Sciences (PNCBN-PN223LH010-008).

M.L.F. is a Career Investigator of CONICET-UNC. U.R. and L.P. are recipients of Georg Forster research fellowships, Alexander von Humboldt Foundation, Germany. The visit of L.P. and C.A. to the Membrane Biophysics group led by A.J.G.-S. was supported by a short-term fellowship from the German Academic Exchange Service (DAAD) within the program Research Stays for University Academics and Scientists. L.P. was a recipient of a Wood-Whelan Research Fellowship from the International Union of Biochemistry and Molecular Biology (IUBMB) and of an Emerging Leaders in the Americas Program (ELAP) scholarship from the Government of Canada for a research stay in the group of Prof. C.M.Y. at the University of Toronto.

## DECLARATION OF INTERESTS

The authors declare no competing interests.

## Notes

### Competing Interest Statement

The authors have declared no competing interest.

